# Tremor-Aware Human Activity Recognition for Parkinson’s Disease Through Physiologically Informed Data Augmentation

**DOI:** 10.64898/2026.12.14.773903

**Authors:** Lina Cesilia Røinås-Andersson, Mladen Veletić, Ilangko Balasingham, Mohammad Zoofaghari

## Abstract

Inertial measurement unit (IMU) sensors have been widely employed in human activity recognition (HAR), movement monitoring, and the assessment and management of motor impairments associated with neurological disorders. However, movement disturbances, such as involuntary tremor, dyskinesia, and muscle spasms, can significantly degrade activity classification performance by introducing artifacts into the recorded signals. Model-based data augmentation offers a promising approach to improving classification robustness by incorporating physiologically informed movement disturbances into training data. In this study, we propose a physiologically informed, model-based tremor augmentation framework to improve the robustness of IMU-based activity recognition. A nonlinear stochastic model is employed to generate synthetic tremor signals superimposed on healthy-subject recordings to construct a tremor-augmented dataset for training and evaluating activity recognition models. The results demonstrate that tremor-augmented training maintains robust classification performance across sensor configurations, achieving a maximum macro F1-score of **96.1%**, corresponding to a **31.4%** reduction in the remaining F1 deficit compared to the clean-signal evaluation scenario. The proposed model is applied to and evaluated on a real-world Parkinsonian tremor dataset.

## 1 Introduction

Human Activity Recognition (HAR) using wearable sensors has become an important research area in ubiquitous computing, with applications in healthcare [1]. HAR systems distinguish static postures, such as sitting, from dynamic activities, including walking and cycling, supporting applications in remote patient monitoring, rehabilitation, mobility assessment, fall detection, and sports monitoring. Recognizing ongoing activities also provides context for task-specific analyses, such as gait, balance, and tremor assessment. Wearable sensor-based HAR enables continuous and non-invasive monitoring in real-world environments, facilitating long-term health assessment outside clinical settings. Modern HAR systems typically rely on multiple sensor modalities, including accelerometers, gyroscopes, magnetometers, and physiological signals. Multisensor data fusion improves robustness and classification performance compared to single-sensor approaches, particularly in complex activity scenarios [2].

The performance and reliability of HAR models can be affected by sensor noise and motion artifacts. In particular, tremor introduces additional signal components that may overlap with the frequency content and temporal characteristics of voluntary activities. Consequently, models trained on clean data may experience degraded performance when applied to tremor-affected signals [3]. While previous studies have explored sensor selection and sampling frequency optimization, they typically consider clean conditions, leaving the impact of tremor on optimal system design largely unexplored. Conventional data augmentation techniques, such as Gaussian noise, rotation, and scaling, do not explicitly account for the physiological characteristics of Parkinsonian tremor or its dependence on tremor severity, activity type, and sensor location.

To address this gap, we employ a model-based induced tremor framework to evaluate HAR performance without relying on large amounts of patient data. The framework superimposes simulated tremor signals onto healthy subject data, enabling coverage of rare or unavailable scenarios and facilitating model development with limited Parkinson’s datasets. By systematically combining voluntary motion with tremor artifacts, it allows the identification of tremor severity thresholds beyond which HAR accuracy degrades. This approach also supports potential diagnostic applications and activity-aware therapy scheduling, for example in essential tremor patients undergoing deep brain stimulation.

The main contributions of this work are summarized as follows:

- Physiologically informed tremor augmentation: A stochastic nonlinear tremor simulation framework incorporating severity-, activity-, and body-location-dependent characteristics to generate tremor-affected multimodal inertial signals.
- Tremor-aware activity recognition: A systematic evaluation of the effects of model-based tremor augmentation on multisensor activity recognition performance and robustness compared with clean-data training.
- Sensor configuration: An exhaustive evaluation of sensor subset configurations to characterize their effects on classification performance.

## 2 Related Work

HAR using wearable sensors has been widely studied, with much work focusing on multisensor data fusion to improve classification performance and robustness by exploiting complementary information from different modalities [4]. While most HAR research focuses on healthy subjects, relatively few studies have investigated activity recognition in neurological disorders such as Parkinson’s disease (PD), where abnormal movement patterns introduce challenges related to domain shift and model generalizability. Albert et al. [5] investigated activity recognition using a single mobile phone accelerometer across healthy subjects and PD patients. Classification accuracy decreased from 86% to approximately 60% when models trained on healthy subjects were evaluated on PD patients [6]. In contrast, training on PD patient data achieved 76% accuracy under subject-wise cross-validation, highlighting the domain shift between healthy and PD populations. Davidashvilly et al. [3] investigated the generalizability of HAR models trained on healthy subjects to PD patients. To mitigate domain shift, they employed data augmentation techniques, including rotation, Gaussian noise, and scaling. Their results showed improved robustness, with F1-scores increasing from near-zero to approximately 30–36% in cross-domain settings. However, performance remained limited, and the generic augmentation strategies did not explicitly model the characteristic temporal patterns of tremor.

In addition to robustness, recent research has focused on energy-efficient wearable HAR systems operating under limited battery capacity and computational resources. Contoli et al. [7] reviewed energy-aware HAR approaches, highlighting the impact of sensor selection, sampling frequency, and model complexity on recognition performance and energy consumption. Yamane et al. [8] evaluated the impact of sampling frequency on HAR performance, showing that reducing it from 100 Hz to 10 Hz does not significantly affect recognition performance across most activities. Liu et al. [9] proposed a framework for jointly optimizing sensor modalities and sampling rates, demonstrating that both can be reduced while maintaining comparable classification performance. Their results also indicate that sensors contribute differently to activity recognition and require different sampling rates. However, these studies typically consider clean and controlled conditions, leaving the impact of tremor on optimal sensor configurations and sampling strategies largely unexplored.

Several studies have investigated data augmentation to improve classification performance and generalizability in wearable sensor-based PD applications. Um et al. [10] investigated data augmentation for wearable sensor-based PD monitoring using convolutional neural networks (CNNs). Rotation achieved the best results among individual augmentation methods, while combining rotation, permutation, and time-warping increased classification accuracy from 77.52% to 86.88%. Davidashvilly et al. [11] further investigated cross-population generalization using the MHEALTH and PAMAP2 datasets alongside real PD recordings. They evaluated different deep learning architectures, data augmentation, and domain adaptation methods, achieving a maximum F1-score of 49.79% when combining augmentation with domain adaptation. However, their augmentation strategies relied primarily on generic signal transformations rather than physiological modelling of Parkinsonian tremor. Furthermore, the influence of tremor severity, activity-dependent movement disturbances, and sensor configurations on classification robustness was not systematically investigated.

## 3 Methodology

A tremor-aware HAR framework is proposed in this section to investigate how Parkinsonian tremor affects the classification performance of wearable HAR systems. A CNN-based HAR model is trained using tremor-augmented data, considering different sensor configurations and tremor severity grades. We first describe the tremor simulation model and how the simulated tremor signals are superimposed on the clean HAR dataset according to the type of activity. The tremor signals are mapped onto the accelerometer, gyroscope, and magnetometer measurements of IMUs, which are commonly used for HAR. Subsequently, we present the employed CNN architecture, which is trained and evaluated using both clean and tremor-augmented datasets.

### 3.1 Physiologically Informed Tremor Simulation Model

The simulation framework is designed to reproduce key physiological characteristics of Parkinsonian tremor while allowing systematic and controllable generation of tremor-corrupted training data. Tremor is simulated using a second-order nonlinear stochastic dynamical model, inspired by established mathematical models of pathological tremor [12, 13]. Such models capture key characteristics of tremor signals, including non-sinusoidal oscillations, amplitude variability, and stochastic fluctuations, which are not adequately represented by purely sinusoidal processes. The tremor process is modeled as a stochastic van der Pol oscillator,

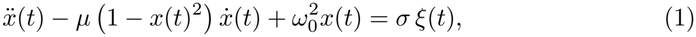

where *x*(*t*) denotes the dimensionless latent tremor state, *µ* controls the nonlinearity of the oscillation, *ω*_0_ = 2*πf*_0_ determines the nominal tremor frequency, *σ* determines the stochastic excitation strength, and *ξ*(*t*) is zero-mean Gaussian white noise. The system is expressed in first-order state-space form and numerically integrated using the Euler–Maruyama method. The resulting signals are resampled to match the sensor sampling frequency. For each signal window, the nominal tremor frequency *f*_0_ is randomly sampled in the range 3.5–7 Hz. Parkinsonian tremor is most commonly reported in the range of approximately 4–6 Hz, although broader ranges of about 3–7 Hz have been described in the literature [14, 15].

To account for differences between IMU modalities, the latent tremor state *x*(*t*) is used to generate accelerometer perturbations, while its temporal derivative 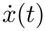 is used to generate gyroscope perturbations. This phenomenological mapping allows both sensor modalities to share the same underlying tremor dynamics without explicitly modeling the complete biomechanical relationship between limb displacement, acceleration, and angular velocity. Accordingly, the scalar tremor signal *s*(*t*) is defined as

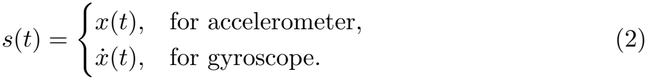

To introduce directional coherence across sensor axes, the scalar tremor signal is projected onto a three-dimensional unit vector, **v**, defined as

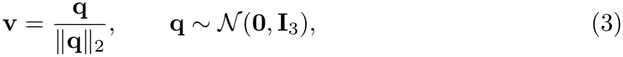

where **q** is a three-dimensional standard Gaussian random vector and **I**_3_ is the identity matrix. This formulation ensures a uniform distribution of tremor directions over the unit sphere. The direction vector is randomly sampled for each temporal window and remains fixed throughout the window duration. For the accelerometer, **v** represents the direction of the acceleration perturbation, whereas for the gyroscope, it represents the axis of tremor-induced rotation.

The scalar tremor signal is normalized with respect to its RMS value, scaled to the desired tremor amplitude, and added to the original sensor measurements, **z**(*t*),

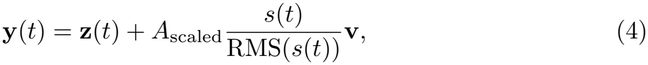

where **y**(*t*) denotes the tremor-corrupted sensor measurements and *A*_scaled_ represents the scaled tremor amplitude. This formulation ensures directional coherence across sensor axes while preserving the temporal characteristics of the underlying tremor process. *A*_scaled_ is dependent on both activity type and sensor location, given by

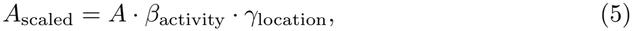

where *A* denotes the modality-specific base tremor amplitude, *β*_activity_ is an activity-dependent scaling factor, and *γ*_location_ is a body-location-dependent scaling factor. The simulation parameters, including tremor frequency, severity scaling, activity-dependent modulation, and body-location-specific amplitudes, were initially derived from published clinical studies [14–18] and subsequently informed by empirical analysis of an independent PD dataset [19].

#### Severity-Dependent Tremor Amplitude

The tremor amplitude is controlled by selecting the base amplitude *A* from predefined accelerometer RMS intervals corresponding to clinically inspired tremor severity levels ranging from mild to severe, according to the unified PD rating scale UPDRS [20]. To obtain physiologically realistic tremor amplitudes, RMS values were derived from wrist-mounted IMU measurements of resting tremor reported by Keba et al. [16]. Approximate amplitude ranges were visually extracted from the reported boxplots of acceleration and angular velocity for different tremor severity levels. The resulting values are summarized in Table 1.

**Table 1.**
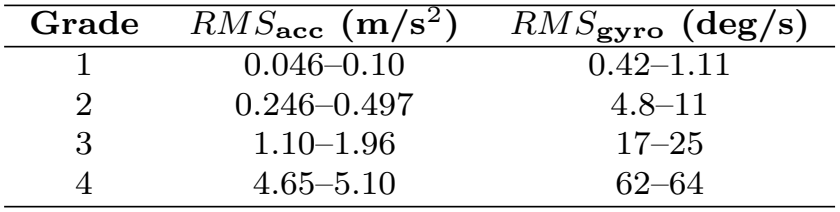
Approximate wrist-tremor RMS ranges extracted from boxplots reported by Keba et al. [16]. The values represent accelerometer and gyroscope tremor amplitudes associated with different Parkinsonian tremor severity levels according to the UPDRS.

To preserve a consistent relationship between accelerometer and gyroscope tremor amplitudes, the accelerometer RMS amplitude is used as the primary amplitude reference, while the corresponding gyroscope RMS amplitude is derived using a severity-dependent scaling factor,

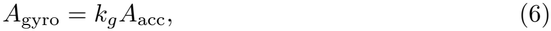

where *A*_acc_ and *A*_gyro_ denote the base accelerometer and gyroscope tremor amplitudes, respectively, and *k*_*g*_ is the gyroscope-to-accelerometer amplitude scaling factor, expressed in (deg*/*s)*/*(m*/*s^2^). The initial values of *k*_*g*_ were estimated from the ratio between the midpoint gyroscope and accelerometer RMS amplitudes reported in Table 1, i.e.,

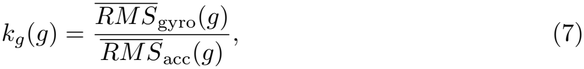

where *g* ∈ {1, 2, 3, 4} denotes the tremor severity grade and 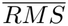 represents the midpoint of the corresponding RMS interval. The resulting estimates of *k*_*g*_ were approximately 10.5, 21.3, 13.7, and 12.9 for severity grades 1–4, respectively. Considering the approximate nature of the values extracted from the reported boxplots, these estimates and the corresponding accelerometer RMS intervals were slightly adjusted for use in the simulation. The final parameters are summarized in Table 2.

**Table 2.** Final simulation parameters for the four Parkinsonian tremor severity levels, including the wrist accelerometer RMS interval and the corresponding gyroscope-to-accelerometer amplitude scaling factor (*k*_*g*_).

| **Grade** | *k<sub>g</sub>* | *A*<sub>**acc**</sub> **(m/s<sup>2</sup>)** |
|---|---|---|
| 1 (mild) | 11 | 0.05–0.10 |
| 2 (mild–moderate) | 22 | 0.25–0.50 |
| 3 (moderate–severe) | 14 | 1.10–2.00 |
| 4 (severe) | 13 | 4.65–5.10 |

For each signal window, a tremor severity grade is first sampled, and an accelerometer RMS amplitude is randomly selected from the corresponding severity-specific interval. The selected amplitude represents the reference wrist tremor amplitude, while the corresponding gyroscope amplitude is derived using (6). Accordingly, the modality-specific base tremor amplitude is defined as

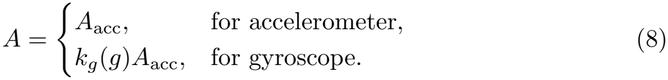

This formulation links the tremor amplitudes of both sensor modalities to the same underlying tremor severity grade.

#### Activity- and Body-Location-Dependent Modulation

To characterize the physiological and activity-dependent properties of Parkinsonian tremor, several features were extracted from each signal window, including the accelerometer RMS amplitude, tremor-band RMS amplitude within the 3.5–7 Hz frequency band, dominant tremor frequency, and the ratio between gyroscope and accelerometer RMS amplitudes. These features were analyzed globally and separately for different activities and sensor locations. The analysis was conducted using PD data, control data (clean baseline), and control data with superimposed simulated tremor. The corresponding feature distributions were compared to assess the extent to which the simulated signals covered the characteristics observed in real Parkinsonian data.

#### Activity-dependent modulation

Clinical evidence indicates that postural tremor amplitude is lower than resting tremor in approximately 70% of PD patients, equal in 25%, and higher in only 5% [17]. Accordingly, the initial activity-dependent scaling factors were selected to reflect the commonly observed suppression of resting tremor during voluntary movements, with *β*_activity_ = 1 representing the reference resting tremor amplitude.

The empirical analysis of the Parkinson’s disease dataset revealed activity-dependent differences in tremor amplitude, supporting the inclusion of *β*_activity_ in the simulation model. Relative RMS amplitudes were analyzed across different activities using the activity of unlocking and opening a door as an empirical reference. The analysis further indicated that different tremor amplitude ranges exhibited different activity-dependent behavior. Consequently, the activity-dependent scaling factor was extended to depend on both activity type and tremor severity grade, i.e.,

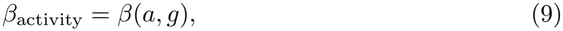

where *a* denotes the activity type. The final scaling factors were informed by the relative tremor amplitudes observed during activities in the PD dataset, including calibration, unlocking and opening a door, putting on a cardigan, and preparing toast. These activities were mapped to relevant activities in the MHEALTH dataset, which is used to conduct the primary experiments in this paper [21]. For activities without a direct correspondence, the scaling factors were guided by physiological observations reported in the literature [22–24] and modeling assumptions. The resulting activity- and severity-dependent values are summarized in Table 3.

**Table 3.** Activity- and severity-dependent tremor modulation factors (*β*_activity_) used in the simulation model.

| **Activity** | **Grade 1** | **Grade 2** | **Grade 3** | **Grade 4** |
|---|---|---|---|---|
| Standing still | 0.80 | 0.89 | 0.78 | 0.72 |
| Sitting and relaxing | 1.10 | 1.10 | 1.15 | 1.20 |
| Lying down | 1.05 | 1.05 | 1.08 | 1.10 |
| Walking | 0.80 | 0.89 | 0.78 | 0.72 |
| Climbing stairs | 0.90 | 0.94 | 0.89 | 0.86 |
| Waist bends forward | 1.00 | 1.00 | 1.00 | 1.00 |
| Frontal elevation of arms | 0.80 | 0.82 | 0.90 | 0.72 |
| Knees bending (crouching) | 1.00 | 1.00 | 1.00 | 1.00 |
| Cycling | 0.70 | 0.70 | 0.70 | 0.65 |
| Jogging | 1.00 | 1.00 | 1.00 | 1.00 |
| Running | 1.00 | 1.00 | 1.00 | 1.00 |
| Jump front & back | 1.00 | 1.00 | 1.00 | 1.00 |

#### Body-location-dependent modulation

Since the base tremor amplitude *A* was derived from wrist-mounted IMU measurements, it represents a reference upper-limb resting tremor amplitude. Parkinsonian tremor is most commonly present in the upper extremities, particularly in the distal upper limbs, but may also manifest in the lower limbs [18]. Accordingly, tremor amplitudes at other body locations are modeled relative to the arm tremor amplitude.

The empirical analysis further revealed spatial differences in accelerometer RMS amplitudes across sensor locations [25]. Lower-arm sensors generally exhibited higher RMS amplitudes than upper-arm sensors, while substantially lower amplitudes were observed at the head-mounted sensor [26, 27]. To quantify these spatial differences, the median accelerometer RMS amplitude was computed for each sensor location across all Parkinson patient windows and normalized relative to the location exhibiting the highest median amplitude. The resulting values are summarized in Table 4.

**Table 4.** Median accelerometer RMS amplitudes observed at different sensor locations in the Parkinson’s disease dataset, normalized relative to the location with the highest median amplitude.

| **Body location** | **RMS (m/s<sup>2</sup>)** | **Relative amplitude** |
|---|---|---|
| Lower Right (reference) | 1.017 | 1.00 |
| Lower Left | 0.718 | 0.71 |
| Upper Right | 0.620 | 0.61 |
| Upper Left | 0.500 | 0.49 |
| Head | 0.332 | 0.33 |

These observations support the inclusion of a body-location-dependent scaling factor in the simulation model. However, since the sensor locations in the PD dataset do not directly correspond to all sensor locations in the MHEALTH dataset, the body-location scaling factors are selected based on a combination of physiological observations and simplified modeling assumptions,

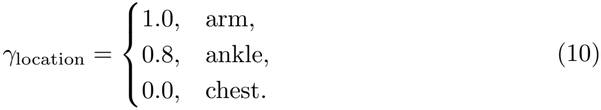

The arm is assigned the reference amplitude, while a reduced amplitude is assigned to the ankle to approximate the predominance of Parkinsonian tremor in the upper extremities. Direct tremor augmentation at the chest is omitted as a simplifying assumption. This formulation maintains a consistent underlying tremor severity across all sensors within the same temporal window while accounting for activity- and body-location-dependent variations in tremor amplitude.

#### Magnetometer Tremor Modeling

For magnetometer signals, tremor is modeled using tremor-induced rotational perturbations derived from the gyroscope tremor component rather than independent additive noise. Based on (4), the tremor-induced angular velocity vector is expressed as

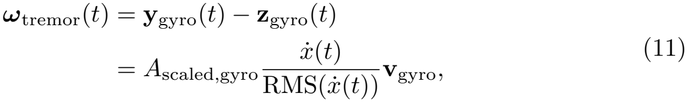

where **z**_gyro_(*t*) and **y**_gyro_(*t*) denote the original and tremor-corrupted gyroscope measurements, respectively, *A*_scaled,gyro_ denotes the scaled gyroscope tremor amplitude, and **v**_gyro_ is the unit vector defining the axis of tremor-induced rotation. Combining (6) and (5), the scaled gyroscope tremor amplitude is explicitly given by

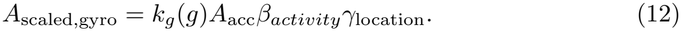

Accordingly, only the tremor-induced angular velocity component is used to derive the additional rotational perturbations of the magnetometer measurements. After converting the angular velocity from deg/s to rad/s, the incremental rotational perturbation during each sampling interval is computed as

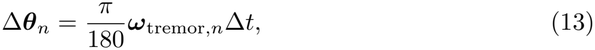

where *n* denotes the discrete-time sample index, *ω*_*tremor,n*_ = *ω*_*tremor*_(*n*Δ*t*), Δ*t* = 1*/f*_*s*_, and *f*_*s*_ denotes the sensor sampling frequency. The incremental rotations are accumulated over time to construct a cumulative rotation matrix **R**_*n*_,

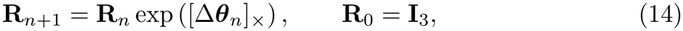

where [·]_*×*_ denotes the skew-symmetric matrix representation of a three-dimensional vector and **R**_*n*_ represents the additional active rotation of the sensor induced by tremor.

The original magnetometer vector **m**_*n*_ is then transformed as

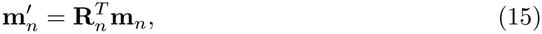

where 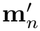 denotes the tremor-corrupted magnetometer signal. This formulation maintains the relationship between gyroscope and magnetometer perturbations by deriving both from the same underlying rotational tremor component, while preserving the magnitude of the original magnetic field vector. The rotational perturbation provides a simplified approximation of tremor-induced orientation changes superimposed on the original sensor motion.

The generated tremor perturbations are introduced after signal segmentation and resampling but before per-window normalization, allowing the tremor-induced variations to propagate through the remaining preprocessing stages without altering the underlying activity labels.

### 3.2 Model architecture

Fig. 1 illustrates the architecture of the proposed CNN-based multisensor HAR model, which employs feature-level fusion to integrate information from different sensor streams. Each sensor is independently processed by a dedicated CNN feature extractor comprising two convolutional blocks, followed by adaptive average pooling to accommodate different sampling frequencies. The extracted features are transformed into 128-dimensional embeddings and concatenated into a unified feature representation of dimension 128*k*, where *k* denotes the number of selected sensors. Finally, a multilayer perceptron (MLP) with two hidden layers performs activity classification. This modular architecture enables flexible sensor selection while maintaining a consistent classification framework across different sensor configurations.

**Fig. 1.**
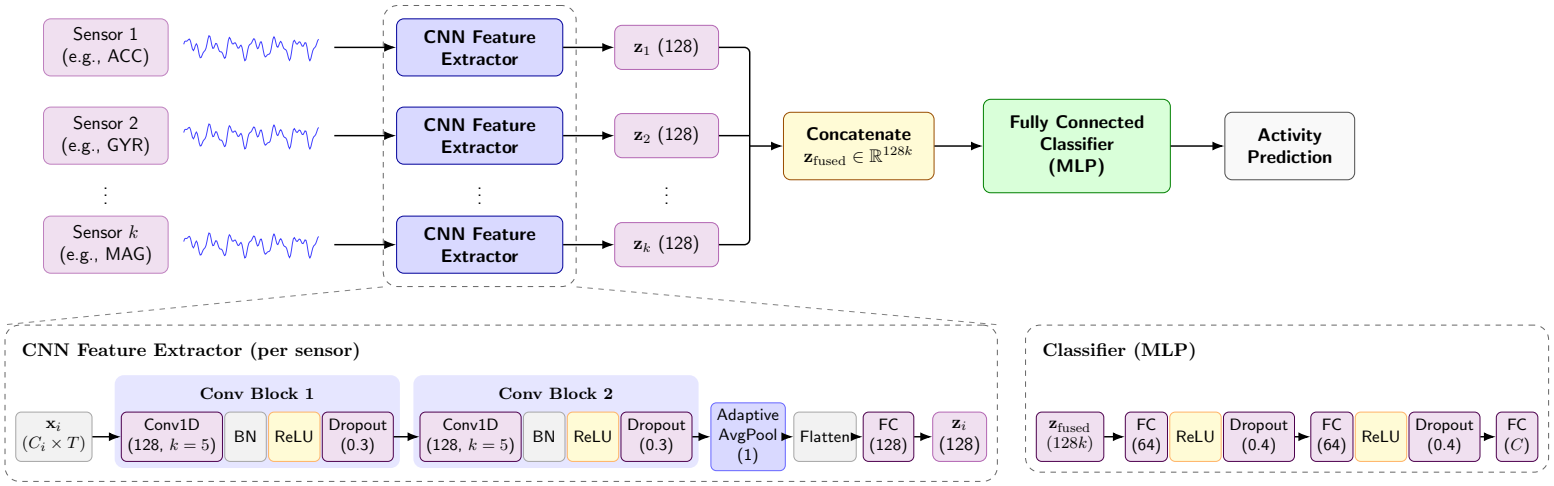
Multi-sensor CNN-based architecture for human activity recognition. Each sensor signal is independently processed by a CNN feature extractor to generate a 128-dimensional embedding. The embeddings are concatenated and passed to a fully connected classifier for activity prediction.

### 3.3 Sensor subset evaluation framework

To systematically evaluate sensor importance, sensor redundancy, and resource-efficient sensor configurations, an exhaustive sensor subset evaluation framework is developed. For a given sensor subset size *k*, independent HAR models are trained and evaluated independently for every possible combination of *k* sensors. Model selection is performed using validation macro F1-score with early stopping, after which the best-performing model is evaluated on a separate unseen test set. For a candidate sensor set containing *N* sensors, the framework evaluates all 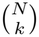 possible sensor combinations of size *k*. Repeating this process for all subset sizes results in a total of 2^*N*^ − 1 non-empty sensor combinations. By varying the sensor subset size together with the training and evaluation data, the framework enables systematic analysis of how sensor selection influences activity recognition performance and robustness to signal degradation. Specifically, it allows investigation of (i) the relative importance of individual sensors and sensing modalities, (ii) how recognition performance changes as the number of available sensors is reduced, (iii) which sensor combinations provide the best trade-off between recognition performance and sensing resources, and (iv) whether tremor-aware training improves robustness to signal degradations.

## 4 Results and discussion

This section compares the performance of the baseline model trained on clean data with the proposed tremor-augmented model, investigating the effects of sensor subset size, sensor configuration, and tremor severity. Finally, the proposed model is evaluated on a real PD dataset to assess its generalization capability.

### 4.1 Performance evaluation of the proposed tremor-augmented model

The original MHEALTH dataset without simulated tremor or additional signal corruption is referred to as the *clean dataset*, while the dataset augmented with simulated tremor covering the full spectrum of severities (clean, mild-to-moderate, and moderate-to-severe) is referred to as the *tremor dataset*.

The synchronized sensor signals are segmented into non-overlapping windows of 4 seconds, each assigned the corresponding activity label. Each sensor channel is normalized independently within each window using z-score normalization, 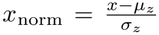, where *µ*_*z*_ and *σ*_*z*_ denote the mean and standard deviation of the corresponding sensor channel within the window. Tremor signals are superimposed before resampling, normalization, and window segmentation to preserve realistic signal degradation throughout preprocessing. Three scenarios are considered to evaluate the contribution of tremor augmentation: a model trained and evaluated on clean data (C/C), a model trained on clean data and evaluated on tremor-added signals (C/T), and a model trained and evaluated on tremor-augmented data (T/T). An exhaustive ablation study was conducted over all 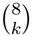 possible sensor combinations for each subset size *k* ∈ {1, …, 8}, with each combination trained and evaluated across 10 random seeds.

Fig. 2 illustrates the macro F1-score on clean signals using the original and clean-augmented training datasets. Classification performance improves most prominently when increasing the sensor count from one to four, with diminishing returns beyond four sensors. The larger performance variation for smaller sensor subsets highlights the importance of sensor selection. Furthermore, increasing the training data volume through clean-data augmentation provides limited performance benefits.

**Fig. 2.**
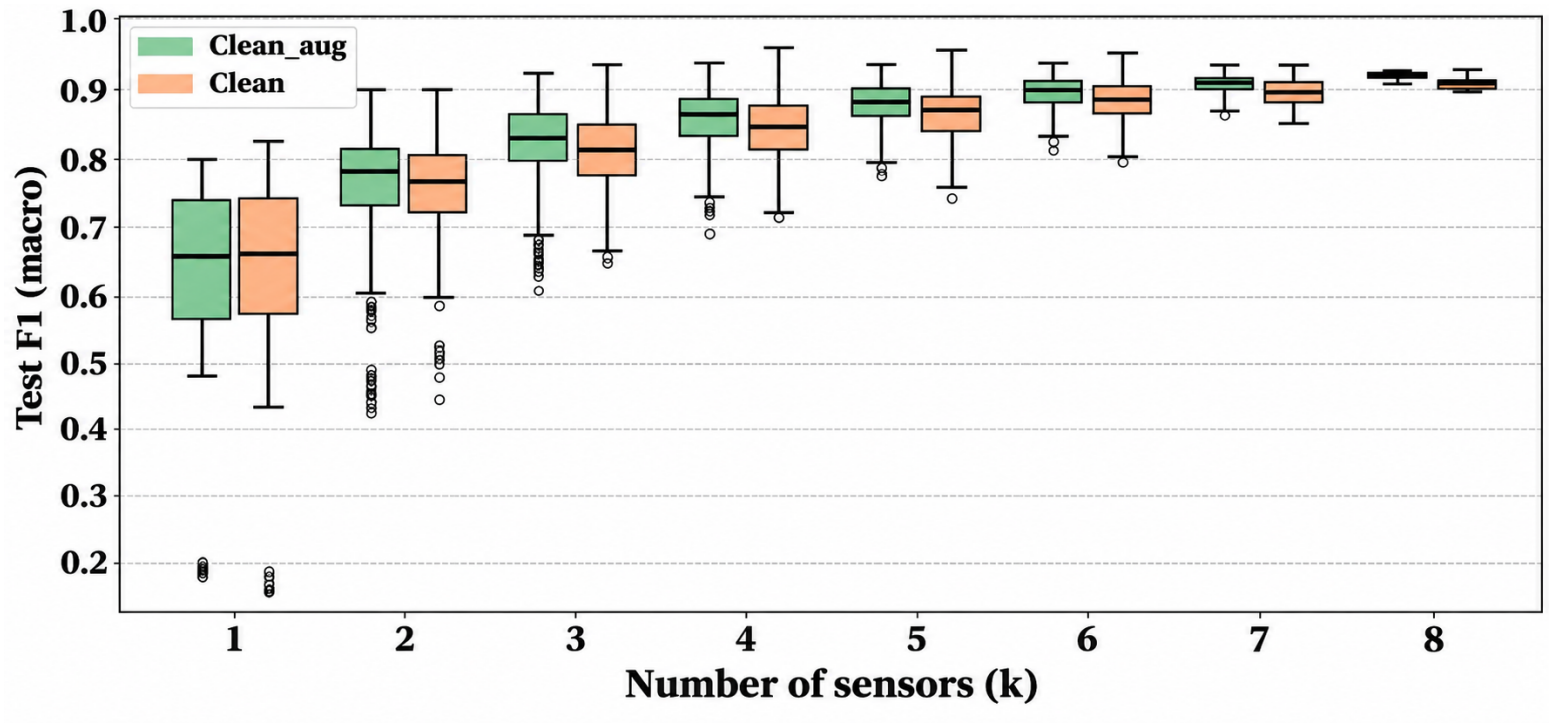
Macro F1-score versus the number of sensors for clean and clean-augmented datasets, averaged over 10 random seeds for each sensor combination.

We further augment the dataset using the tremor model described in Section 3 and train a new activity classification model. Fig. 3 compares the performance of the clean and tremor-augmented models on tremor-added signals. The median macro F1-score increases from approximately 0.65–0.78 for C/T to 0.75–0.96 for T/T, depending on the number of sensors. Furthermore, T/T exhibits considerably lower variability across sensor combinations, particularly with two or more sensors, demonstrating improved classification performance and reduced sensitivity to sensor selection. Fig. 4 illustrates the best-performing sensor combination for each subset size (*k*) under C/T and T/T, where colored dots indicate the selected sensors. T/T consistently outperforms C/T across all sensor counts. The maximum macro F1-score increases from 0.9433 for C/T using four sensors to 0.9610 for T/T using six sensors, corresponding to an absolute improvement of approximately 1.8 percentage points and a 31.4% reduction in the remaining F1 deficit relative to perfect classification.

**Fig. 3.**
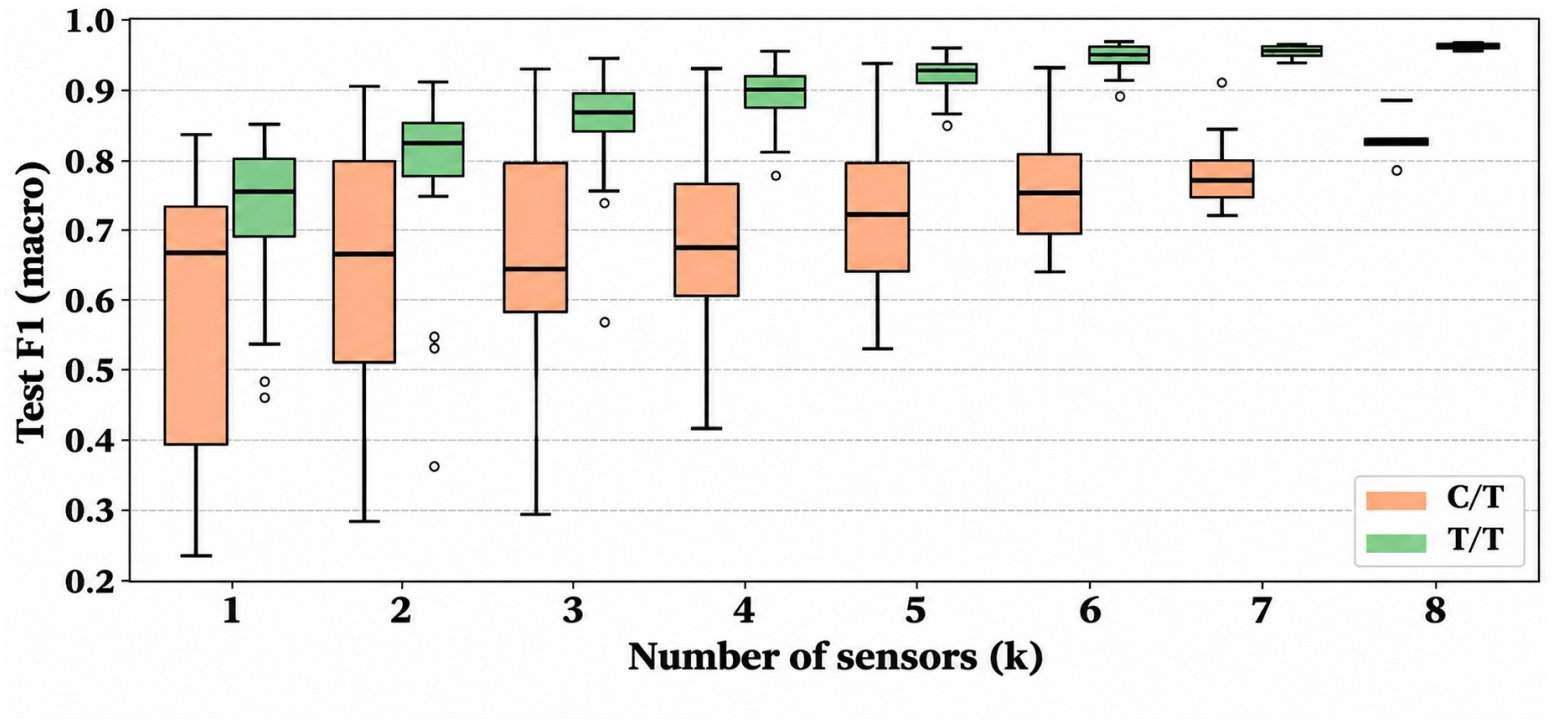
Macro F1-score versus the number of sensors for clean and tremor-augmented datasets, averaged over 10 random seeds for each sensor combination.

**Fig. 4.**
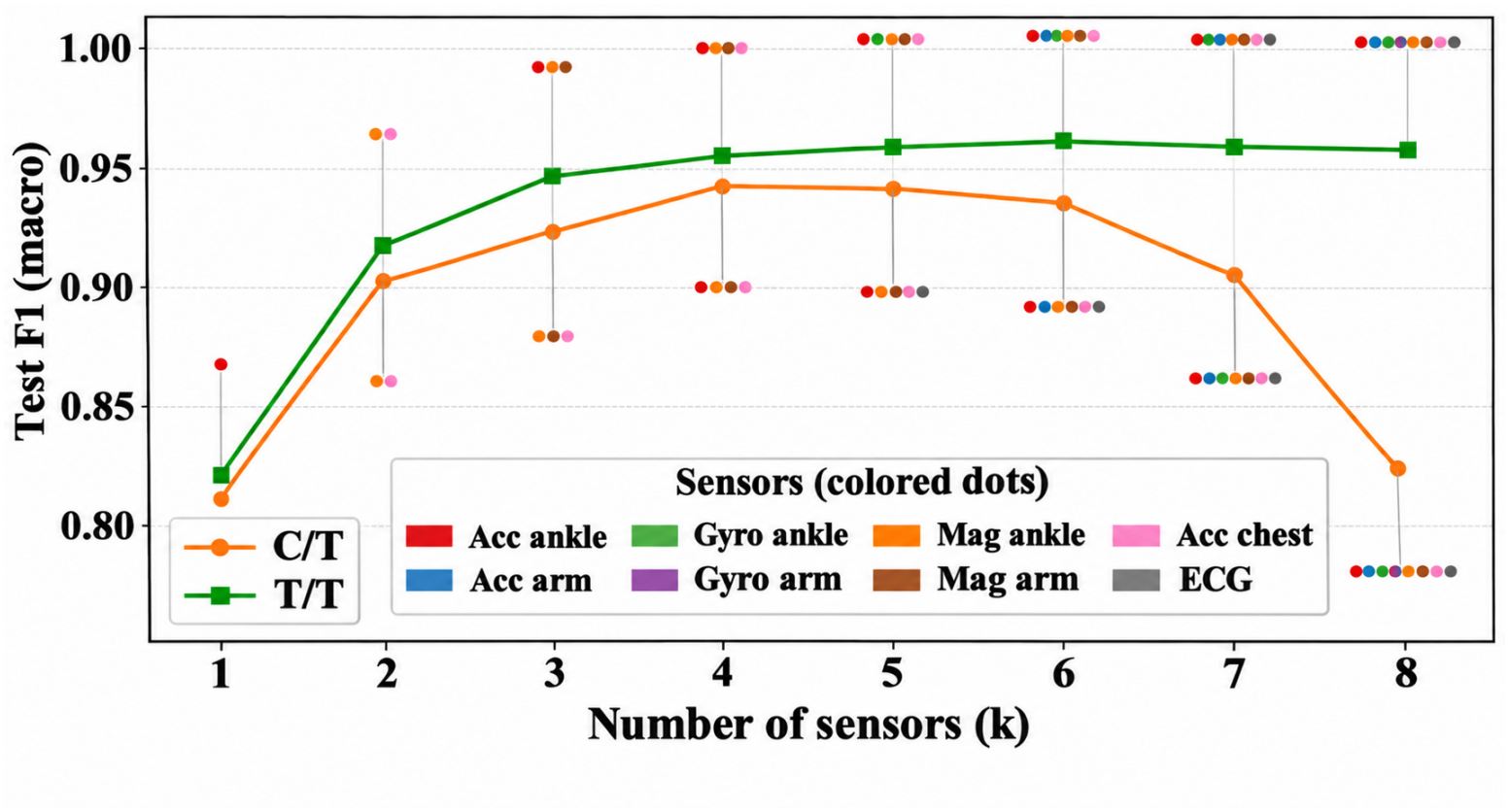
Best achievable macro F1-score versus the number of sensors for C/T and T/T. Dot colors denote the best sensor configuration for each subset size.

Fig. 5 illustrates the impact of tremor severity on the best-performing sensor combinations. As severity increases, the C/T scenario exhibits considerable performance degradation, particularly with eight sensors, where the macro F1-score decreases from 95.8% to 85.1%. In contrast, T/T maintains macro F1-scores above 93% even at the highest severity. Furthermore, the four-sensor configuration generally outperforms the eight-sensor configuration at higher severity levels. These results represent the best-performing combinations, while performance variability across sensor combinations increases with tremor severity.

**Fig. 5.**
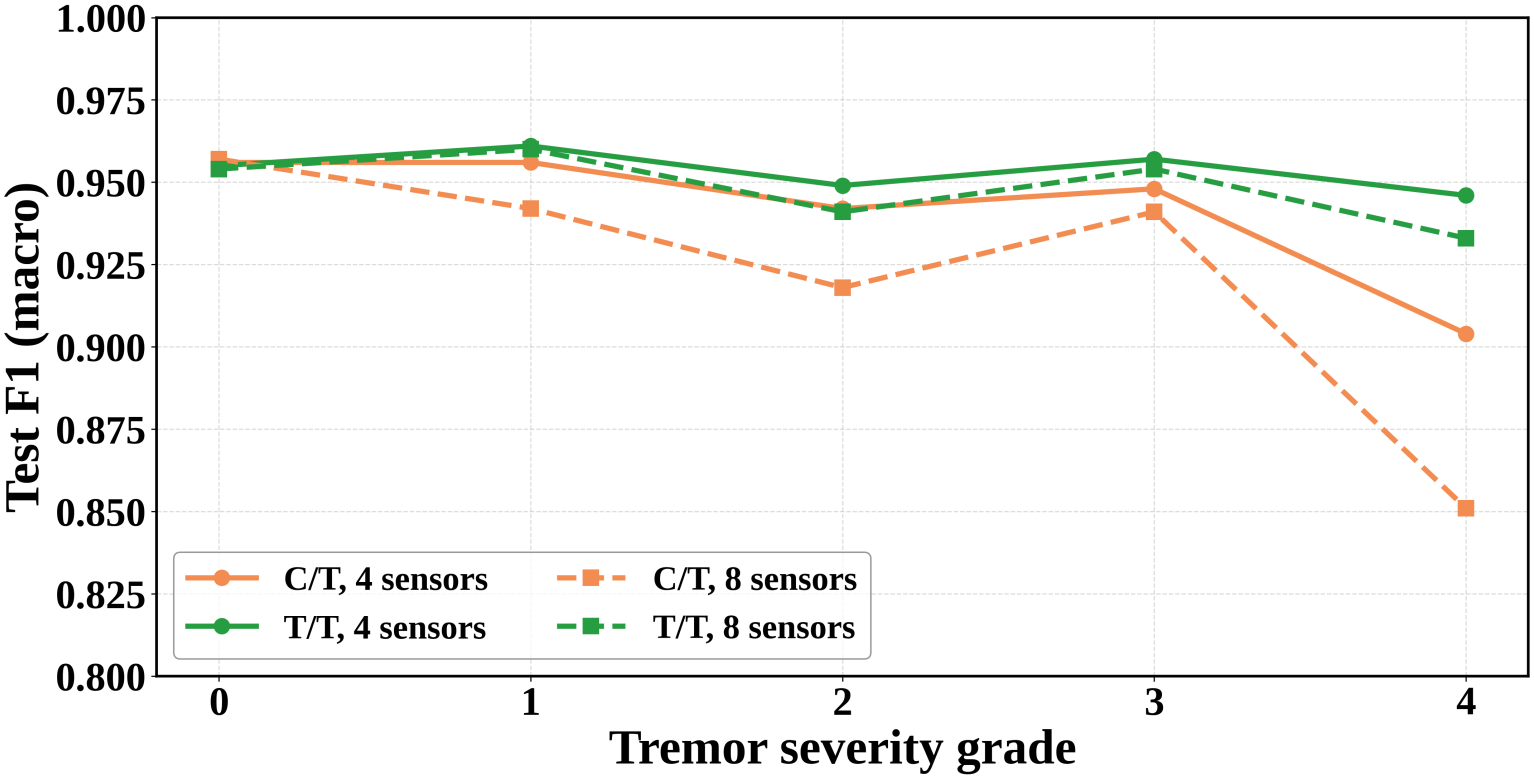
Macro F1-score versus tremor severity grade (0–4) for *k*=4 (Acc ankle, Mag ankle, Mag arm, and Acc chest) and *k*=8 sensors under C/T and T/T.

### 4.2 Validation of tremor-augmented model on real PD data

For external validation, we employed the publicly available PD dataset introduced by Russell et al. [28], comprising 34 participants (15 PD patients and 19 healthy controls) aged 40–85 years. Five nine-axis IMUs positioned on the left and right upper and lower arms and head recorded acceleration, angular velocity, and magnetic field measurements at 50 Hz. Participants performed three activities of daily living (unlocking and opening a door, buttoning and unbuttoning a cardigan, and preparing toast), each repeated three times. An additional standing calibration posture with arms resting at the sides was recorded.

Two identical CNN classifiers were trained using healthy control recordings. The baseline model was trained exclusively on the original recordings, whereas the second model was trained on recordings augmented with simulated tremor generated by the proposed framework. Both models were evaluated on held-out PD recordings. Fig. 6 presents the confusion matrices of both models. Tremor augmentation improved the macro F1-score from 74.81% to 77.89%, corresponding to an absolute improvement of 3.08 percentage points and a 12.2% reduction in the F1 deficit relative to perfect classification. Activity-specific F1-scores improved by approximately 4.7, 3.7, 1.4, and 2.4 percentage points for calibration, key, cardigan, and toast, respectively. For calibration and key, improvements were primarily attributed to increased precision despite reduced recall. In contrast, recall for cardigan and toast increased from 83.7% to 88.9% and from 65.2% to 74.1%, respectively, accompanied by reduced misclassification as key. These findings demonstrate the potential of physiologically informed tremor augmentation to improve generalization from healthy control recordings to real Parkinsonian movements, with activity-dependent classification improvements.

**Fig. 6.**
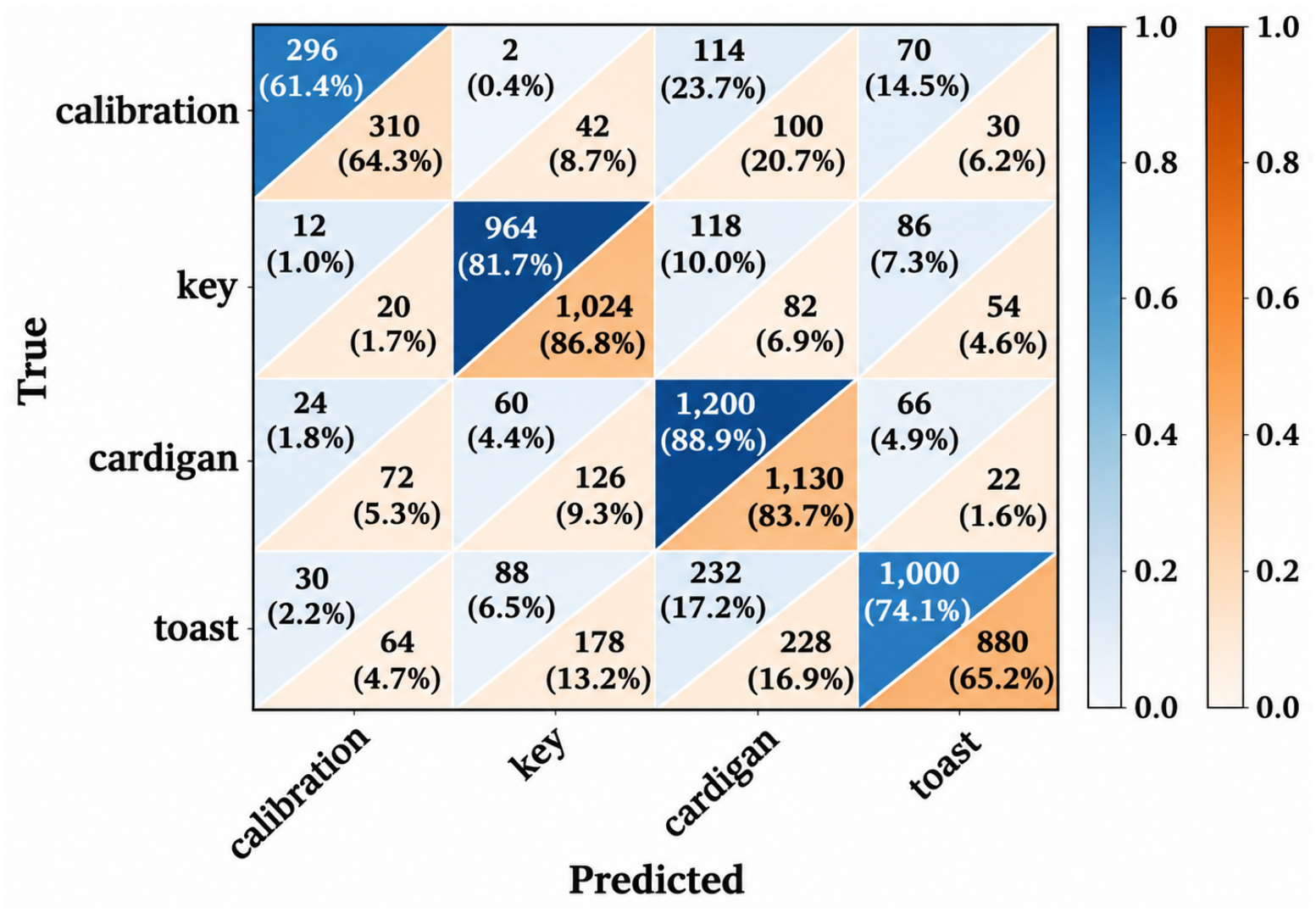
Confusion matrices for held-out PD recordings [28] using CNN models trained on (i) original healthy control recordings (orange) and (ii) tremor-augmented healthy control recordings (blue).

## 5 Conclusion

This paper introduced a physiologically informed tremor augmentation model for human activity recognition. The proposed framework was evaluated using a comprehensive, multiclass, multisensor dataset collected from healthy subjects, as well as a real PD dataset containing a limited number of activities. The results demonstrated robust classification performance across different sensor subset sizes, sensor configurations, and tremor severity grades. The proposed nonlinear tremor model, incorporating activity-dependent scaling, enables the generation of a large volume of augmented signals that can potentially complement real patient data, which are often difficult and costly to collect through clinical experiments. Looking ahead, the framework could be further refined using patient-specific recordings and extended to a broader range of daily activities. Furthermore, establishing a relationship between tremor severity and activity patterns in patients with PD could provide valuable insights for developing personalized, activity-aware therapeutic strategies.

## References

[1] Bibbò L, Vellasco MMBR. Human Activity Recognition (HAR) in Healthcare. Applied Sciences. 2023;13(24):13009. 10.3390/app132413009.

[2] Noori FM, Riegler M, Uddin MZ, Tørresen J. Human Activity Recognition from Multiple Sensors Data Using Multi-fusion Representations and CNNs. ACM Transactions on Multimedia Computing, Communications, and Applications (TOMM). 2020;16:1–19.

[3] Davidashvilly S, Cardei M, Hssayeni M, et al. Deep neural networks for wearable sensor-based activity recognition in Parkinson’s disease: investigating generalizability and model complexity. BioMedical Engineering OnLine. 2024;23(1):17. 10.1186/s12938-024-01214-2.

[4] John A, Cardiff B, John D.: A Review on Multisensor Data Fusion for Wearable Health Monitoring. Available from: https://arxiv.org/abs/2412.05895.

[5] Albert MV, Toledo S, Shapiro M, Kording K. Using Mobile Phones for Activity Recognition in Parkinson’s Patients. Frontiers in Neurology. 2012;3:158. 10.3389/fneur.2012.00158.

[6] Albert MV, Toledo SD, Shapiro MB, Kording KP. Using Mobile Phones for Activity Recognition in Parkinson’s Patients. Frontiers in Neurology. 2012;3:158. 10.3389/fneur.2012.00158.

[7] Contoli C, Freschi V, Lattanzi E. Energy-aware human activity recognition for wearable devices: A comprehensive review. Pervasive and Mobile Computing. 2024;104:101976. 10.1016/j.pmcj.2024.101976.

[8] Yamane T, Kimura M, Morita M. Effects of Sampling Frequency on Human Activity Recognition with Machine Learning Aiming at Clinical Applications. Sensors. 2025;25(12):3780. 10.3390/s25123780.

[9] Liu M, Zhao Z, Geißler D, Zhou B, Suh S, Lukowicz P.: CoSS: Co-optimizing Sensor and Sampling Rate for Data-Efficient AI in Human Activity Recognition. Available from: https://arxiv.org/abs/2401.05426.

[10] Um TT, Pfister FMJ, Pichler D, Endo S, Lang M, Hirche S, et al. Data Augmentation of Wearable Sensor Data for Parkinson’s Disease Monitoring Using Convolutional Neural Networks. In: Proceedings of the 19th ACM International Conference on Multimodal Interaction (ICMI). ACM; 2017. p. 216–220.

[11] Davidashvilly S, Cardei M, Hssayeni M, Chi C, Ghoraani B. Deep neural networks for wearable sensor-based activity recognition in Parkinson’s disease: investigating generalizability and model complexity. BioMedical Engineering OnLine. 2024;23(1):17. 10.1186/s12938-024-01214-2.

[12] Timmer J, Lauk M, Pfister G. Evidence for nonlinear deterministic dynamics in physiological tremor. Biological Cybernetics. 2000;83(5):473–480.

[13] Beuter A, Edwards R, Titcombe MS. Mathematical modeling of human tremor. In: Nonlinear Dynamics in Physiology and Medicine. Springer; 2003. .

[14] Raethjen J, Lindemann M, Schmaljohann H, Wenzelburger R, Pfister G, Deuschl G. Multiple oscillators are causing parkinsonian and essential tremor. Movement Disorders. 2000;15(1):84–94. 10.1002/1531-8257(200001)15:1⟨84::AID-MDS1014⟩3.0.CO;2-K.

[15] Elble RJ, Koller WC. Tremor. Baltimore: Johns Hopkins University Press; 1990.

[16] Keba M, Bachmann M, Lass J, Rätsep T. Assessing Parkinson’s Rest Tremor from the Wrist with Accelerometry and Gyroscope Signals in Patients with Deep Brain Stimulation: An Observational Study. Journal of Clinical Medicine. 2025;14(6):11. 10.3390/jcm14062073.

[17] Milanov I. Clinical and electromyographic examinations of Parkinsonian tremor. Parkinsonism & Related Disorders. 2000;6(4):229–235.

[18] Schwingenschuh P, Van der Stouwe M, Pandey S, et al. Clinical neurophysiology for tremor: Common questions in clinical practice. Parkinsonism & Related Disorders. 2025;130:107196. 10.1016/j.parkreldis.2024.107196.

[19] Russell J, Inches J, Carroll C, Bergmann J.: A five-sensor IMU-based Parkinson’s disease patient and control dataset including three activities of daily living. Dryad. Available from: 10.5061/dryad.fbg79cp1d.

[20] Smid A, Elting JWJ, van Laar T, ten Kate JM, Oterdoom DLM, Tamasi K, et al. Perioperative quantification of MDS-UPDRS-III tremor measurements in patients with Parkinson’s disease using accelerometry. Journal of Neural Transmission. 2026;133(7):1457–1469. 10.1007/s00702-026-03132-0.

[21] Banos O, Garcia R, Saez A.: MHEALTH. 10.24432/C5TW22. UCI Machine Learning Repository.

[22] Dirkx MF, Zach H, Bloem BR, Hallett M, Helmich RC. The nature of postural tremor in Parkinson disease. Neurology. 2018;90(13):e1095–e1103. 10.1212/WNL.0000000000005215.

[23] Costanzo M, Marchet F, Leodori G, Cutrona C, De Bartolo MI, Vivacqua G, et al. Neurophysiological features of tremor during walking in Parkinson’s disease. Movement Disorders Clinical Practice. 2025;12(2):226–230. 10.1002/mdc3.14293.

[24] Morrison S, Reilly N, Schussler E, Kerr G. The effect of standing posture on amplitude and variability of postural tremor in Parkinson’s disease. Neuroscience Letters. 2023;805:137220. 10.1016/j.neulet.2023.137220.

[25] van Brummelen EMJ, Ziagkos D, de Boon WMI, Hart EP, Doll RJ, Huttunen T, et al. Quantification of tremor using consumer product accelerometry is feasible in patients with essential tremor and Parkinson’s disease: a comparative study. Journal of Clinical Movement Disorders. 2020;7:4. 10.1186/s40734-020-00086-7.

[26] Lukšys D, Jonaitis G, Griškevičius J. Quantitative Analysis of Parkinsonian Tremor in a Clinical Setting Using Inertial Measurement Units. Parkinson’s Disease. 2018;2018:1683831. 10.1155/2018/1683831.

[27] Fransson PA, Nilsson MH, Niehorster DC, Nyström M, Rehncrona S, Tjernström F, et al. Exploring the effects of deep brain stimulation and vision on tremor in Parkinson’s disease –benefits from objective methods. Journal of NeuroEngineering and Rehabilitation. 2020;17(1):56. 10.1186/s12984-020-00677-3.

[28] Russell J, Inches J, Carroll C, Bergmann J.: A Five-Sensor IMU-Based Parkinson’s Disease Patient and Control Dataset Including Three Activities of Daily Living. Dryad Digital Repository. Publicly available dataset. Available from: 10.5061/dryad.fbg79cp1d.

